# Metabolic flexibility enables bacterial adaptation to changing rhizosphere conditions

**DOI:** 10.64898/2026.12.03.771144

**Authors:** Eber Villa-Rodríguez, Shaun Ferguson, Adrián Gómez-Repollés, Samuel Bourdon, Frederik Bonderup Bech, Benjamin J. Perry, Florian Lamouche, Simon J. Kelly, Jens Stougaard, Simona Radutoiu

## Abstract

The rhizosphere is shaped not only by plant-derived nutrients but also by intense competition within the resident microbiome. Transposon Insertion Sequencing (Tn-seq) has become a powerful approach for defining bacterial fitness determinants, yet how these requirements are modified by the surrounding microbial community remains poorly understood. Here, we used saturated transposon insertion sequencing (Tn-seq) in *Agrobacterium pusense* IRBG74 to compare the genetic requirements for rhizosphere colonisation of *Lotus japonicus* and barley, and to determine how these requirements are modified by the presence of a defined microbial community (DMC). Barley colonisation imposed greater biosynthetic requirements on IRBG74 than *Lotus*, particularly for amino acid, nucleotide, and coenzyme biosynthesis. Addition of a *Lotus*-derived defined microbial community (LjDMC56) increased the number of genes required by IRBG74 for colonisation of the *Lotus* rhizosphere. Notably, the genetic requirements observed in the presence of the microbial community more closely resembled those identified during barley colonisation than those observed during *Lotus* colonisation alone, with shared requirements for cobalamin, branched-chain amino acid, and purine biosynthesis. These requirements were also recapitulated under nutrient-limited growth, showing that restricted nutrient availability and microbial competition impose similar biosynthetic demands on IRBG74 despite representing distinct ecological pressures. By combining functional genomics with a defined ecological context, this study identifies metabolic flexibility and biosynthetic capacity as common and critical determinants of bacterial fitness under both nutritional limitation and microbial competition. Together, these findings provide a framework for understanding ecologically relevant rhizosphere competence and for the improved selection and design of robust microbial inoculants for agricultural applications.

## 1. Introduction

The rhizosphere is one of the most microbially dense environments on Earth, containing up to 10^11^ microbes per gram of plant root [1, 2]. Shaped by plant root exudates and root cell shedding, it accommodates a remarkable taxonomic and functional diversity and is referred to as the ‘plant’s second genome’ due to its profound influence on plant health, survival, and growth [1, 3]. Within this environment, bacteria must adapt to fluctuating nutrient availability, plant-derived stressors, and intense competition from a dense and diverse resident microbial community [4]. Despite rapid advances in our understanding of rhizosphere microbial communities [5], determining the specific genetic characteristics that enable key bacterial strains to persist and compete in this environment remains a fundamental challenge [6]. Furthermore, while considerable research has focused on how plants shape the composition and function of their associated microbiota [7–11], far less attention has been paid to how the community itself modulates the nutritional landscape of the rhizosphere, and consequently the fitness requirements of individual members competing within it.

Transposon Insertion Sequencing (Tn-seq), a technique that combines traditional transposon mutagenesis with next-generation sequencing [12–14] has become a widely used tool for identifying bacterial essential genes under specific conditions [13]. Tn-seq has been successfully applied to plant-microbe interactions, including in plant-associated rhizobia [15–17], yet existing applications have overwhelmingly examined bacteria in isolation and with a specific host, without accounting for the dense and diverse microbial communities that have a major contribution in shaping the rhizosphere conditions [18]. Whether the genetic requirements for rhizosphere fitness are primarily shaped by the plant host alone or are substantially modified by the presence of competing microbes, remains an open question with important implications for understanding microbial ecology and engineering robust plant-associated microbiomes.

*Agrobacterium pusense* IRBG74, originally isolated from *Sesbania cannabina* [19], is a versatile rhizobium capable of colonising both legume and non-legume hosts and promoting plant growth across diverse species [20, 21]. Additionally, IRBG74 can interact with host plants through multiple infection strategies, reflecting a degree of flexibility in host interaction that is relatively rare among rhizobia [22]. This broad host range and interaction versatility make it a particularly attractive model for directly addressing the question of how host identity and microbial competition each contribute to rhizosphere fitness requirements, as it allows direct comparison across contrasting plant environments within a single organism.

In this study, we used Tn-seq to define the genetic traits required by IRBG74 for growth across a range of conditions, from defined *in vitro* media to the rhizospheres of a legume (*Lotus japonicus*) and a non-legume (barley). Importantly, we extended this approach by incorporating a defined Microbial Community (DMC) of 56 members from the *Lj*-SPHERE collection [23–25] into the *Lotus* rhizosphere, enabling direct assessment of how microbial competition shapes bacterial fitness requirements *in situ*, a question that has remained difficult to address experimentally. We identified a core set of genes essential across all rhizosphere conditions, alongside condition-specific fitness determinants reflecting the distinct nutritional landscapes of each host. The gene requirements imposed by microbial competition in the *Lotus* rhizosphere mirrored those of the barley rhizosphere. This suggests that the nutritionally rich environment characteristic of legume roots, and the biosynthetic independence it affords, is effectively eroded by competition, imposing selective pressures equivalent to those of a less permissive host.

## 2. Materials and methods

### 2.1. Bacterial strains, plasmids, and oligonucleotides

The bacterial strains and plasmid used in this study are listed in Table 1. *E. coli* was cultured at 37°C in LB media. *Agrobacterium pusense* IRBG74 was cultured at 28°C on LB, Tryptone-yeast (TY) medium (Beringer, 1974), or Rhizobia defined media (RDM) [25] containing 0.4% (wt/vol) glucose (G/RDM). Antibiotics were added at the following concentrations when appropriate: For *E. coli*: Ampicillin (Amp), 100 μg/mL, Kanamycin (Km), 50 μg/mL. For IRBG74: Neomycin (Nm), 50 μg/mL in broth, 100 μg/mL on agar.

**Table 1.** Strains and plasmids used in this study.

| **Strain or plasmid** | **Relevant characteristics** | **Source/reference** |
|---|---|---|
| *Escherichia coli* |  |  |
| MFD*pir* | MG1655 RP4-2-Tc::[ΔMu1::*aac(3)IV*-Δ*aphA*-Δ*nic*35-ΔMu2::*zeo*] Δ*dapA*::(*erm-pir*) Δ*recA* | [26] |
| ST18 | S17 λ*pir* Δ*hemA* | [27] |
| *Agrobacterium pusense* |  |  |
| IRBG74 | Wild type IRBG74 containing mTn*5*ss*gusA*20 (P*apH-gusA*) Sm/Sp<sup>R</sup> | [28] |
| IRBG74-purH | IRBG74 *purH*::pKNOCK-Km-GG | This study |
| IRBG74-metF | IRBG74 *metF*::pKNOCK-Km-GG | This study |
| IRBG74-aatA | IRBG74 *aaTAch*::pKNOCK-Km-GG | This study |
| IRBG74-leuD | IRBG74 *leuD*::pKNOCK-Km-GG | This study |
| IRBG74-cbiD | IRBG74 *cbiD*::pKNOCK-Km-GG | This study |
| IRBG74-glpK | IRBG74 *glpK*::pKNOCK-Km-GG | This study |
| Plasmids |  |  |
| pJG714 | *nptII*; R6K*γ*; *incP*; suicide Tn*5* delivery | [29] |
| pJG714-Ap | *nptII*; R6K*γ*; *incP*; suicide Tn*5* delivery, Ap<sup>R</sup> | This study |
| pKNOCK-Km | *nptII*; R6K*γ*; *incP* (RK2); Insertion mutagenesis | [30] |
| pKNOCK-Km-GG | nptII; R6K*γ*; incP (RK2) Golden Gate assembly cloning site; Insertion mutagenesis | This study |
| pKNOCK::purH | pKNOCK-Km-GG containing 336 bp IRBG74 *purH* fragment | This study |
| pKNOCK::metF | pKNOCK-Km-GG containing 313 bp IRBG74 *metF* fragment | This study |
| pKNOCK::aatA | pKNOCK-Km-GG containing 285 bp IRBG74 *aaTAch* fragment | This study |
| pKNOCK::leuD | pKNOCK-Km-GG containing 255 bp IRBG74 *leuD* fragment | This study |
| pKNOCK::cbiD | pKNOCK-Km-GG containing 295 bp IRBG74 *cbiD* fragment | This study |
| pKNOCK::glpK | pKNOCK-Km-GG containing 341 bp IRBG74 *glpK* fragment | This study |

### 2.2. Construction of transposon mutant populations

Two independent biological replicate IRBG74 mutant populations were constructed in parallel using the Tn*5* transposon delivery vector pJG714-Ap, therefore the following steps were all performed in duplicate. IRBG74 and *E. coli* MFD*pir* containing pJG714-Ap (Supplementary Data 1) were freshly cultured on LB agar and used to inoculate 5-mL LB overnight starter cultures. Five hundred μL of overnight culture was used to inoculate 50 mL flasks containing LB media and grown for approx. 16 hours. For *E. coli* MFD*pir,* 0.3 mM DAP and 100 μg/mL Amp was added to the media. Twenty five mL of each culture was centrifuged at 4200 RCF for 10, and 20 mins, for *E. coli* and IRBG74, respectively. Each strain was resuspended in 0.5 mL of 1 x PBS before mixing together. The 1 mL of mixed culture was applied as 10 x 100 μL aliquots onto TY agar containing 0.3 mM DAP, and once the spots were dry, the plates were incubated for approx. 16 hours at 28°C. The biparental mating spots were collected using a cell scraper and resuspended in 10 mL of 1 x PBS, after washing twice to remove residual DAP. This 10 mL suspension constitutes the conjugation pool (pre-selection mutant population). From this step onwards the method diverges for construction of the Input mutant populations and the *in vitro* assays.

### 2.3. Construction of Input population

The 10 mL conjugation pool was inoculated into 1 L TY flask containing 50 µg/mL Nm, in duplicate as described previously. Once the flasks reached an OD_600_ between 0.3 and 0.6 the cultures were centrifuged at 10,000 RCF for 20 mins. The pellet was washed in 1 x PBS, centrifuged at 4200 RCF for 15 mins and resuspended in a final volume of 50 mL of 1 x PBS with 10% glycerol (v/v). The final pools were snap frozen in liquid nitrogen as 1 mL aliquots, and stored long-term at −80°C for future use in sequencing library preparation or conditional screening assays.

### 2.4. Rhizosphere screening of Tn-seq mutant populations

*Lotus* and barley seeds were surface-disinfected for 20 minutes in a 1% (v/v) sodium hypochlorite solution, followed by five rinses with autoclaved distilled water. *Lotus* seeds were directly transferred and evenly distributed into Magenta-type boxes (100 seeds per box). For barley, surface-sterilised seeds were placed on filter paper in square Petri plates, incubated at 21°C for three days until germination, and then transferred to boxes (9 seeds per box). Three independent mutant population pools, each consisting of a 1:1 mix of the TY input 1 and 2 aliquots, were prepared. Replicate boxes were each inoculated with 30 mL of one of the mutant population pools diluted in sterile 1/4 B&D media (OD_600_ = 0.003, approximately 1 x 10^8^ cells per box) at five and 12 days after seed transfer for barley and *Lotus*, respectively. The mutant populations were recovered at 10 dpi from each rhizosphere by washing the root material with 30 mL of 1X PBS (pH 7.0) + 0.02% Silwet-L77. The resultant suspensions were centrifuged at 4,700 RCF for 20 min at 4°C and pellets were stored at −80°C before library preparation. Each treatment consisted of three independent biological replicates, comprising two boxes per replicate.

### 2.5. Microbiome rhizosphere screening preparation

*Lj-*SPHERE strains (Supplementary Table 1) were inoculated from glycerol stocks into a 96-well plate containing 1 mL of TSB media (3 g/L) and incubated at 28°C with constant shaking at 180 rpm. After 3 days, each strain was washed twice with 1/4 B&D, and the OD_600_ was recorded. The strains were then pooled at a normalised OD_600_ to a final value of 0.01. In parallel, IRBG74 mutant pools were diluted in 1/4 B&D media to achieve a final OD_600_ of 0.01. For the Tn-Seq screen, *Lotus* boxes prepared as described above were inoculated 12 days after seed transfer with 30 mL of a 1:1 mix of the *Lj-*SPHERE defined microbial community (LjDMC56) pool and the IRBG74 mutant pool. The mutant populations were recovered at 10 dpi from the rhizosphere as described above.

### 2.6. Construction and screening of *in vitro* populations under contrasting nutritional conditions

For the *in vitro* agar assays, duplicate conjugation pools were made in the same manner as previously described. Five mL of each conjugation pool was spread across four Corning 245 mm^2^ plates, two containing G/RDM and two containing TY media, each containing 100 μg/mL Nm. Two plates were used for each media condition to ensure sufficient mutant numbers. The plates were incubated until microcolonies were observable, at which point the two plates of each media condition were collected with a cell scraper into a Falcon tube containing 10 mL 1x PBS. The suspension was centrifuged and the supernatant removed, the remaining pellet was subsequently used for mutant sequencing library preparation.

### 2.7. Mutant sequencing library preparation

For the *in vitro* assays, the pellets were used directly. For the plant assay pellets and the input populations aliquots, they were first thawed slowly on ice. The input aliquots were then pelleted to remove the supernatant. For all pellets, DNA was extracted using the Qiagen DNeasy UltraClean Microbial Kit and assessed using a Nanodrop Spectrophotometer. The Transposon junction sequencing library preparation was performed as detailed in the appendix of Perry (2021), with the exception that we used primer Bio - TruS-PCR1 for the PCR 1 reaction step.

### 2.8. Tn-seq data processing pipeline

Genome annotations for *Agrobacterium pusense* IRBG74 were retrieved from the NCBI RefSeq database (accession: GCF_000499645.1). The RefSeq annotation was generated using the NCBI Prokaryotic Genome Annotation Pipeline (PGAP v6.10) [31]. Additional functional annotations were performed using eggNOG-mapper [32], KEGG [33] and anvi’o v8 [34]. A detailed summary of the genome annotations is provided in Supplementary Table 2.

The Tn-seq libraries were sequenced using Illumina paired end 150 bp sequencing on a Novoseq platform. The reads were inspected for quality using FastQC (v0.11.9). Briefly, the Tn-seq data processing pipeline starts by identifying the Illumina reads containing the Tn*5* sequence tag (TATAAGAGACAG) contained within the transposon mosaic end, with maximum sequence similarity deviation of 20% using cutadapt (v2.6) [35]. The sequence tag was trimmed and the retained sequence (transposon junction) was truncated to 50 bps. The truncated reads were then provided to Bio-Tradis (v1.4.5) [36]. The reads were mapped against the provided bacterial genome by Bio-Tradis using SMALT (v0.7.6). Finally, the mapped reads were utilised to summarise the information as WIG files. The resulting WIG files enabled visualisation of unique insertions along the bacterial genome.

Insertions were quantified per gene, excluding reads mapping to the first 5% and last 10% of each coding sequence. Bio-TraDIS estimated a condition-specific insertion index threshold (change point) from the bimodal distribution of insertion indices, classifying genes as essential, ambiguous or non-essential. For the input population and *in vitro* conditions (n = 2 replicates), replicates were collapsed before gene classification. For rhizosphere conditions (n = 3 replicates), genes were called “required” when the insertion index fell below the change point in at least two replicates [37]. Genes classified as required in the input population were subtracted from each rhizosphere gene set, ensuring that the remaining genes represented environment-specific requirements associated with plant colonisation rather than general requirements for bacterial growth (Figure S1). This stepwise approach ensured robust identification of plant-specific requirements and genetic traits relevant to rhizosphere adaptation and microbial competition.

Over-representation of required genes in each COG category and metabolic pathway was assessed using a one-sided Fisher’s exact test. All annotated genes assigned to the corresponding functional category were used as the background universe (4,338 genes assigned to COG categories, including 566 required genes; and 965 genes assigned to metabolic pathways, including 278 required genes). *p*-values were adjusted for multiple testing using the Benjamini–Hochberg procedure to control the false discovery rate (FDR). Categories with an FDR < 0.05 were considered significantly enriched. Fisher’s exact tests were performed using SciPy, and FDR correction was applied using statsmodels in Python. Enrichment odds ratios and their corresponding FDR-adjusted *p*-values were reported.

### 2.9. Construction of single gene insertion duplication mutagenesis (IDM) mutants

IDM mutants were created in IRBG74 as previously described [38] with the exception of using a modified version of the suicide vector pKNOCK-Km [30] that was adapted to be Golden gate cloning [39] compatible (Table 1). Intrageneic regions of target gene sequence (∼250 - 350 bp) were PCR amplified to include *Bsa*I restriction sites flanking the target sequence to facilitate Golden gate assembly into pKNOCK-Km-GG. The assembly was transformed by electroporation into *E. coli* ST18 cells. Following confirmation of each mutant construct, spot-matings were carried out between the IRBG74 and *E. coli* clone containing the confirmed mutant construct. The spot matings were subsequently purified on TY containing 100 μg/mL Nm without ALA twice to select for successful IRBG74 insertion mutants whilst counterselecting the *E. coli.* The confirmed *E. coli* constructs and IRBG74 mutants are listed in Table 1.

### 2.10. *In vitro* and *in planta* screening of IDM mutants

For *in vitro* screening of the IDM mutant strains, IRBG74-purH, IRBG74-purQ, IRBG74-metF, IRBG74-aatA, IRBG74-leuD, IRBG74-cbiD and IRBG74-glpK were grown in TY broth and washed to remove residual medium. For spot assays, 50 µL of each washed culture was spotted onto TY and G/RDM agar plates supplemented with 100 µg/mL Nm. For liquid growth assays, cultures were adjusted to an OD₆₀₀ of 0.01, and 5 µL was inoculated into 300 µL of either TY or G/RDM medium. Growth was measured by recording OD₆₀₀ at 21 h post-inoculation. Agar plates were inspected and photographed after 72 h of incubation.

For the *in planta* competition assays, *Lotus japonicus* Gifu and *Hordeum vulgare* Golden Promise seeds were surface-sterilised in 1% (v/v) sodium hypochlorite for 20 min, followed by five rinses with autoclaved distilled water. For *Lotus*, three seeds were transferred directly into glass tubes containing a substrate mixture of leca, vermiculite and sand (3:3:1, v/v/v) and evenly distributed across the substrate. For barley, one surface-sterilised seed was placed on filter paper in a square Petri dish and incubated at 21°C for 3 days to allow germination before being transferred to a Magenta box containing the same substrate. Plants were grown for 12 days (*Lotus*) or 5 days (barley) at 21°C under a 16-h light/8-h dark photoperiod and a light intensity of 100 µmol m⁻² s⁻¹. Seedlings were inoculated directly at the root zone with either 1 mL (*Lotus*) or 10 mL (barley) of a bacterial suspension adjusted to an OD₆₀₀ of 0.005. The inoculum contained a 1:1 mixture of wild-type IRBG74 and the corresponding mutant strain, labelled with GFP and mCherry, respectively. At harvest, roots were excised and vortexed for 1 min in PBS (pH 7.0) supplemented with 0.02% Silwet L-77™ [14] to detach associated bacterial cells. The resulting suspensions were passed through a 50-µm mesh filter to remove soil particles and plant debris, transferred to a 96-well plate and analysed using a NovoCyte Quanteon flow cytometer (Agilent Technologies). Total cell counts were acquired, and the two strains were distinguished based on their scatter profiles and fluorescence signals.

### 2.11. Data and code availability

All data and code supporting the findings of this study will be made publicly available upon publication of the peer-reviewed manuscript.

## 3. Results

### 3.1. Genome-wide Tn*5* mutagenesis reveals core genetic requirements in IRBG74

We first constructed a dense Tn*5* insertion library in IRBG74 by conjugative delivery of the suicide vector pJG714-Ap (Figure 1A). Transconjugants were pooled without selection against individual mutants, outgrown in rich TY medium and harvested during exponential phase and sequenced. We recovered 617,742 unique mutants across the three replicons of IRBG74: 284,703 on chromosome I (ChI-2.84 Mbp), 255,684 on chromosome II (ChII-2.04 Mbp) and 77,355 on the symbiotic plasmid (pSym-0.58 Mbp) (Figure 1B). This corresponds to one insertion every 10, 8 and 7.6 bp, respectively. Insertions were recovered along the entire length of each replicon, with no megabase-scale regions devoid of coverage. Although Tn*5* insertion has been reported to weakly favour a GC-rich consensus at the target site [37], insertion density was uncoupled from local GC content and GC skew across all three replicons (Figure 1B).

**Figure 1.**
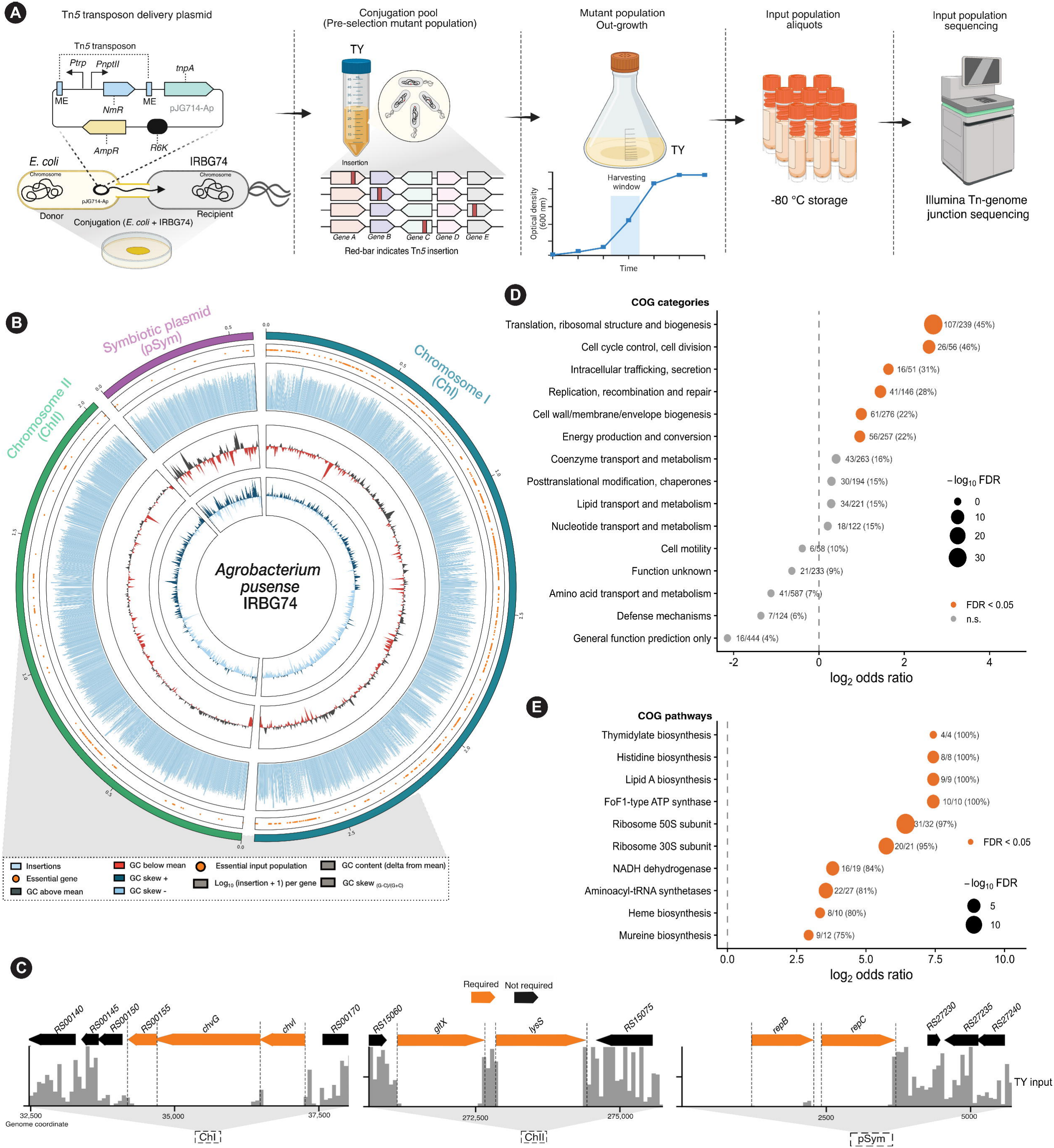
A saturated Tn*5* transposon library defines the essential genome of *Agrobacterium pusense* IRBG74. (A) Library construction. pJG714-Ap was delivered from *E. coli* into IRBG74 by conjugation; transconjugants were pooled, outgrown in TY, aliquoted and sequenced as two independent input populations. (B) Circular genome plot. Outer to inner: coordinates (Mb); essential genes (orange); log₂(insertions + 1) per gene for each replicate (blue); GC content as deviation from the genome mean (red, below; black, above); GC skew (grey). (C) Insertion profiles at representative loci in the outgrowth population. Bar height, insertion frequency; orange, required gene for growth in TY liquid; black, non-required. Coordinates in bp. Enrichment of essential genes in COG categories (top) (D) and metabolic pathways (E) (bottom), as log₂(odds ratio). Point size, −log₁₀(FDR); orange, FDR < 0.05; grey, not significant. Labels, essential genes/total genes per category.

Having established the coverage and complexity of the library, we used Bio-TraDIS [36] to identify genes required for growth in liquid TY medium (see Materials and Methods, Supplementary Table 3). We identified 696 required genes, defined by insertion indices below the essentiality change point, reflecting low insertion densities (Figure 1C). Most of these genes were located on ChI, indicating that this replicon encodes the majority of functions required for growth under free-living conditions (Supplementary Figure 2). This number is comparable to the 491–600 required genes reported for other rhizobia [15, 29, 40]. These genes represented the core genetic requirements for growth in IRBG74 and were predominantly associated with fundamental cellular processes. At the COG level, significant enrichment was observed for six functional categories (Figure 1D). The largest number of required genes was associated with translation and ribosome biogenesis (107/239; 45%), followed by cell cycle control and cell division (26/56; 46%), intracellular trafficking and secretion (16/51; 31%), replication, recombination and repair (41/146; 28%), cell wall/membrane/envelope biogenesis (61/276; 22%), and energy production and conversion (56/257; 22%). Consistent with these enrichments, several pathways associated with core cellular functions showed complete or near-complete requirements (Figure 1E). All genes encoding the 30S ribosomal subunit (21/21), F₀F₁-type ATP synthase (10/10), lipid A biosynthesis (9/9) and histidine biosynthesis (8/8) were required for growth. Similarly, near-complete requirements were observed for the 50S ribosomal subunit (31/32) and aminoacyl-tRNA synthetases (22/27).

Together, these results define a conserved core of genetic requirements associated with fundamental cellular processes in IRBG74 and demonstrate that the transposon library provides sufficient genome-wide insertion coverage to identify genes required for growth. This establishes a robust baseline for evaluating condition-specific fitness across subsequent screens.

### 3.2. The barley rhizosphere imposes critical biosynthetic demands absent in the legume rhizosphere

IRBG74 is a competent coloniser of both legume and cereal roots [21, 22], providing an opportunity to identify the genetic determinants of rhizosphere colonisation across distinct host environments. To investigate this, we used two taxonomically different hosts, *Lotus japonicus* (hereafter *Lotus*) and *Hordeum vulgare* (barley) which were previously characterised to have a differential exudate profile [41]. We subjected the Tn*5* input population to selection in the *Lotus* and barley rhizospheres and recovered bacterial populations after 10 days for sequencing (Figure 2A). Both hosts supported substantial recovery of the mutant population, yielding on average 122,477 and 226,117 unique mutants from *Lotus* and barley rhizospheres, respectively. These population sizes are comparable to those reported in previous Tn-seq studies [42, 43].

**Figure 2.**
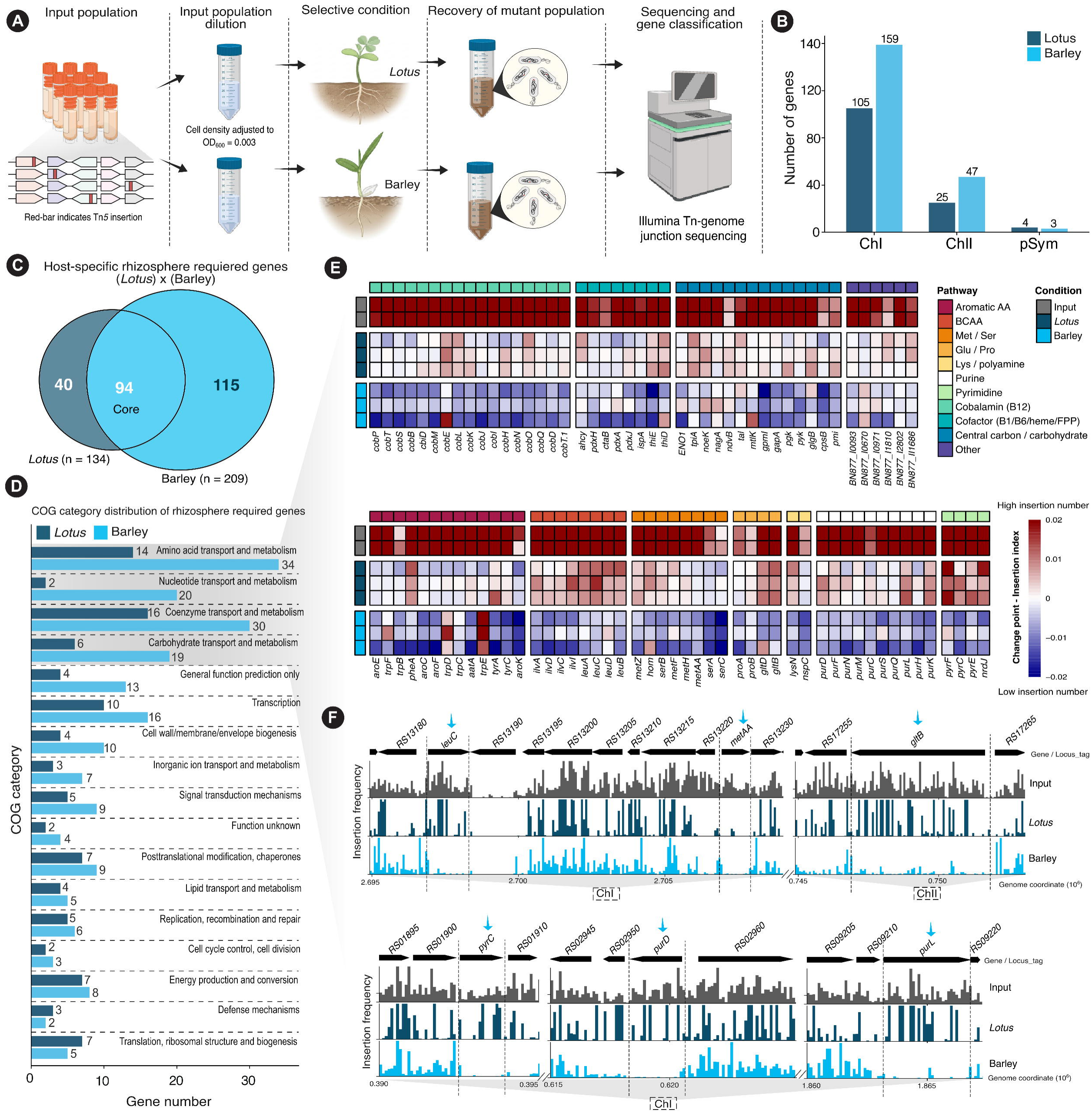
The barley rhizosphere imposes broader biosynthetic requirements than the legume rhizosphere. (A) Experimental design. The input population was inoculated onto *Lotus* (*Lotus japonicus*) and barley (*Hordeum vulgare*); bacterial populations were recovered from the rhizosphere after 10 days and sequenced. Genes required in each rhizosphere were identified by subtracting those already required in the TY-grown input population. (B) Rhizosphere-required genes per replicon for *Lotus* (dark blue) and barley (light blue). ChI, chromosome I; ChII, chromosome II; pSym, symbiotic plasmid. (C) Overlap between the genes required on *Lotus* (n = 134) and barley (n = 209). The 94 shared genes define the core requirement for rhizosphere colonisation. (D) COG category distribution of rhizosphere-required genes on each host. (E) Insertion indices and insertion profiles at selected loci. Heatmaps show Δ = [(change point)–(insertion index per gene)] (red, high insertion number; blue, low) in the input population and in each rhizosphere, with genes grouped by pathway (top colour bar). (F) Profiles below show insertion frequency along the genome for the input (grey), *Lotus* (dark blue) and barley (light blue). Coordinates in bp.

In addition to those genes required for survival in TY broth, survival in the barley rhizosphere required 209 genes (Supplementary Table 4), compared to 134 for *Lotus* (Supplementary Table 5). These genes were primarily located on the chromosomes, with 159 and 47 genes on chromosomes I and II, respectively, for barley, compared with 105 and 25 for *Lotus*. While the pSym is strictly required for symbiotic association with legume hosts, it emerged that it has only a limited contribution to survival in barley/*Lotus* rhizosphere. Only four and three genes located on pSym were required in the rhizosphere. Across gene sets, 94 were required in both hosts (Figure 2C), revealing a common genetic requirement for colonisation of each host. Interestingly, there were substantial host-specific requirements, with barley in particular necessitating almost three times as many genes as for *Lotus* (115 versus 40). Functional categorisation of the 94 shared genes revealed requirements for core metabolic functions and stress responses (Supplementary Figure 3A). These included genes involved in aromatic amino acid biosynthesis via the shikimate pathway (*aroA, aroC, aroF, aroK*), tryptophan biosynthesis (*trpA, trpB*), as well as central carbon metabolism (g*apA, pyk, mdh, manX, rpe*), and cellular stress responses and regulation (*trxA, recF, recR, spoT, dksA, ntrC*) (Supplementary Figure 3B). The shared requirement for amino acid biosynthesis is consistent with previous studies identifying these pathways as important for rhizosphere persistence across rhizobial and non-rhizobial bacteria [15, 44–46]. Thus, despite differences in the overall genetic demands imposed by the two hosts, IRBG74 relies on a common core of metabolic, stress-response, and regulatory functions for colonisation of the two rhizospheres.

The additional functional requirements for barley colonisation were dominated by genes involved in coenzyme transport and metabolism as well as amino acid and nucleotide transport and metabolism, which primarily differentiated the two hosts (Figure 2D). In amino acid metabolism, mutants affected in branched-chain (*ilvA, ilvI, leuA, leuB, leuC*), and methionine / serine (*metF, metH, serA, serB, serC*) biosynthesis, as well as glutamate (*gltB*), lysine (*lysN*) and tyrosine synthesis (*tyrA, tyrC*), were depleted from the barley rhizosphere but persisted on *Lotus* (Figure 2E, F). A similar pattern was observed for nucleotide biosynthesis (*pur and pyr* clusters), and cofactor biosynthesis (thiamine, cobalamin) (Figure 2E, F). Within the purine pathway, however, *purH* was depleted on both hosts, in contrast to the remaining *pur* genes. *PurH* catalyses the terminal steps of *de novo* purine biosynthesis, and its loss leads to accumulation of the intermediate AICAR, which is growth-inhibitory [47–49]. Hence, its requirement may reflect this specific consequence in both hosts rather than a general demand for purine biosynthesis.

Together, these findings indicate that the barley rhizosphere presents a more nutritionally limited environment relative to *Lotus*, which provides IRBG74 with greater access to metabolites or precursors for critical amino acids, nucleotides and cofactors, whereas colonisation of barley depends more strongly on endogenous production of these compounds.

### 3.3. Microbial competition reshapes the fitness landscape for IRBG74 within the legume rhizosphere

Rhizosphere colonisation in nature occurs in the presence of a resident microbial community, where members compete for the same host-derived resources. To investigate how competition with other taxa alters the genetic requirements of IRBG74 during rhizosphere colonisation, we co-inoculated the input population onto *Lotus* together with LjDMC56, a Defined Microbial Community of 56 strains isolated from the *Lotus* root microbiome [23, 25] and spanning 15 families across the Pseudomonadota, Actinomycetota and Bacillota (Figure 3A, B). Bacterial populations were recovered after 10 days and processed as above. Despite the presence of the resident microbial community, substantial recovery of the IRBG74 mutant population was maintained, with an average of 144,179 unique insertion mutants detected.

**Figure 3.**
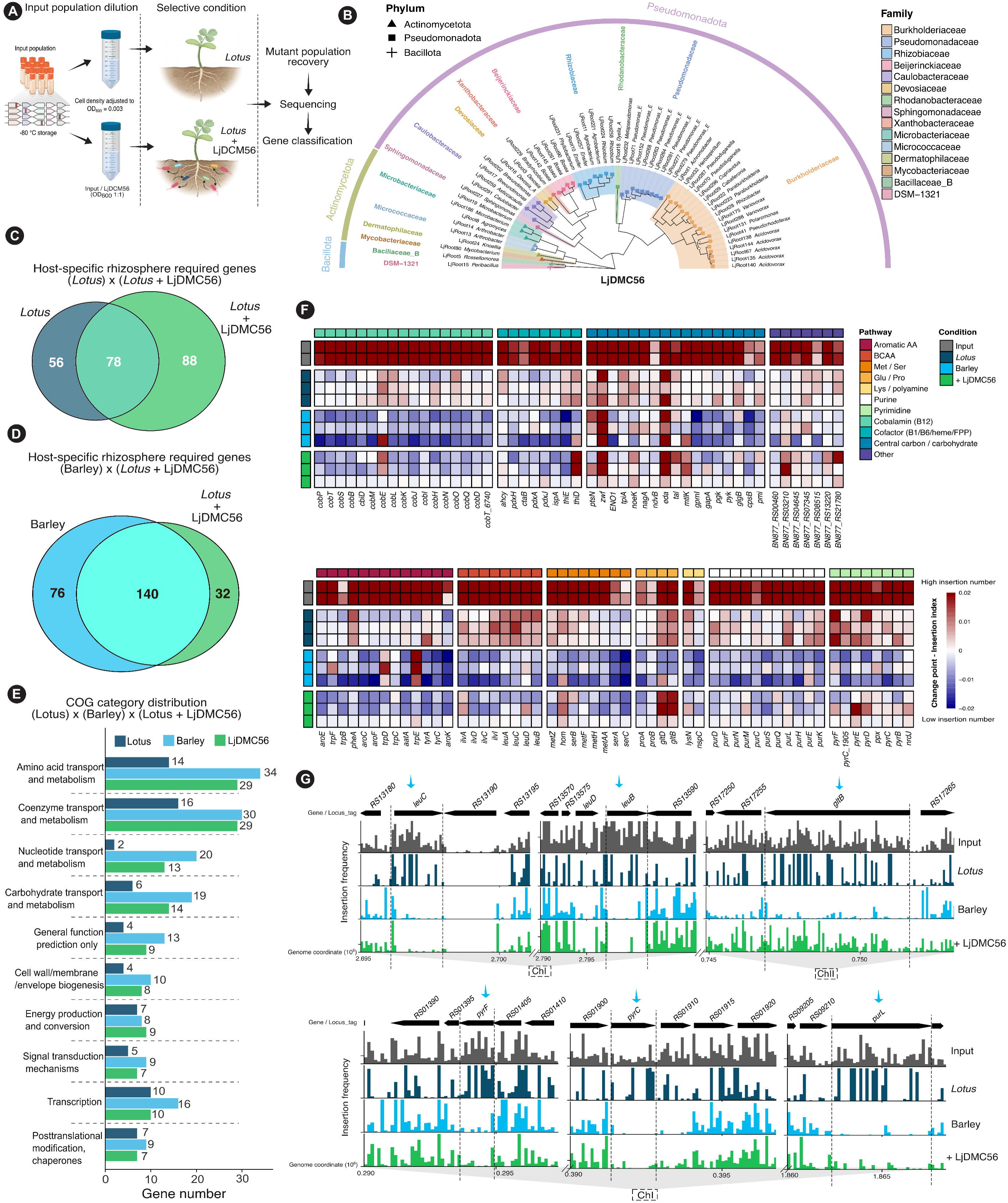
Microbial competition selects the underlying genetic requirements for colonisation of the legume rhizosphere. (A) Experimental design. The input population was inoculated onto *Lotus* (*Lotus japonicus*) alone or co-inoculated with LjDMC56; bacterial populations were recovered from the rhizosphere and sequenced, and condition-specific requirements were identified. (B) Phylogeny of the 56 strains comprising LjDMC56, isolated from the *Lotus* root. Symbols indicate phylum and colours indicate family. (C) Venn diagram showing the overlap between the genes required for colonisation of *Lotus* alone (n = 134) and in the presence of LjDMC56 (n = 166). (D) Upset plot showing intersections between the genes required on *Lotus*, on barley and on *Lotus* + LjDMC56. (E) COG category distribution of rhizosphere-required genes under each condition. (F) Heatmaps show Δ = [(change point)–(insertion index per gene)] (red, high insertion number; blue, low) in the input population and in each condition, with genes grouped by pathway (top colour bar). (G) Insertion frequency along the genome at selected loci for the input (grey), *Lotus* (dark blue), barley (light blue) and *Lotus* + LjDMC56 (green). Coordinates in bp.

IRBG74 required 166 genes to colonise *Lotus* in the presence of LjDMC56 (Supplementary Table 6), compared to 134 in its absence (Figure 3C). Of these, 78 were required under both conditions, whereas 88 were specific to the community context, indicating that competition imposes additional genetic demands rather than altering the requirements for host colonisation. Interestingly, the requirements imposed in the presence of LjDMC56 resembled those imposed during colonisation of barley more closely than those of *Lotus* when alone, sharing 140 genes with barley compared with 78 shared exclusively with *Lotus* (Figure 3D). These additional requirements imposed by LjDMC56 were predominantly biosynthetic, with amino acid transport and metabolism, nucleotide transport and metabolism, and coenzyme transport and metabolism accounting for most of the difference between conditions (Figure 3E). This distribution mirrors the results observed on barley when IRBG74 mutant population was applied alone, suggesting that the two conditions impose demands of the same functional nature (Figure 3E).

Comparing the three conditions directly showed that this extends to the level of individual pathways (Figure 3F, G). Mutants affected in biosynthesis of branched-chain amino acids (*ilvA, ilvI, leuA, leuB, leuC*), methionine (*metF, metH*), serine (*serA, serB, serC*) and proline (*proA, proB*), which persisted in the *Lotus* rhizosphere in the absence of other competing taxa, were depleted in the presence of LjDMC56 to an extent comparable with that observed on barley. A similar pattern was observed for purine biosynthesis (*pur* cluster), cofactor biosynthesis (thiamine and cobalamin), and to a lesser extent for pyrimidine biosynthesis (*pyr* cluster) (Figure 3G).

Collectively, these findings suggest that microbial competition increases the dependence of IRBG74 on endogenous biosynthesis, shifting its metabolic requirements towards those observed during colonisation of barley.

### 3.4. Biosynthetic requirements during root colonisation converge with a nutrient limitation signature

The substantial overlap in genetic requirements during barley colonisation and *Lotus* colonisation in the presence of LjDMC56 suggested that IRBG74 faces similar nutritional constraints in both environments. In particular, the increased requirement for genes involved in *de novo* amino acid and nucleotide biosynthesis pointed towards a greater reliance on endogenous biosynthetic capacity. This raised the question of whether these patterns reflect limited nutrient availability in the rhizosphere or whether nutrient acquisition and utilisation become constrained by the additional demands associated with host interactions and microbial competition. To investigate this, we compared the genetic requirements of IRBG74 during growth in defined minimal medium (G/RDM), which lacks exogenous amino acids and nucleotides, with those during growth in nutrient-rich TY medium (Figure 4A).

**Figure 4.**
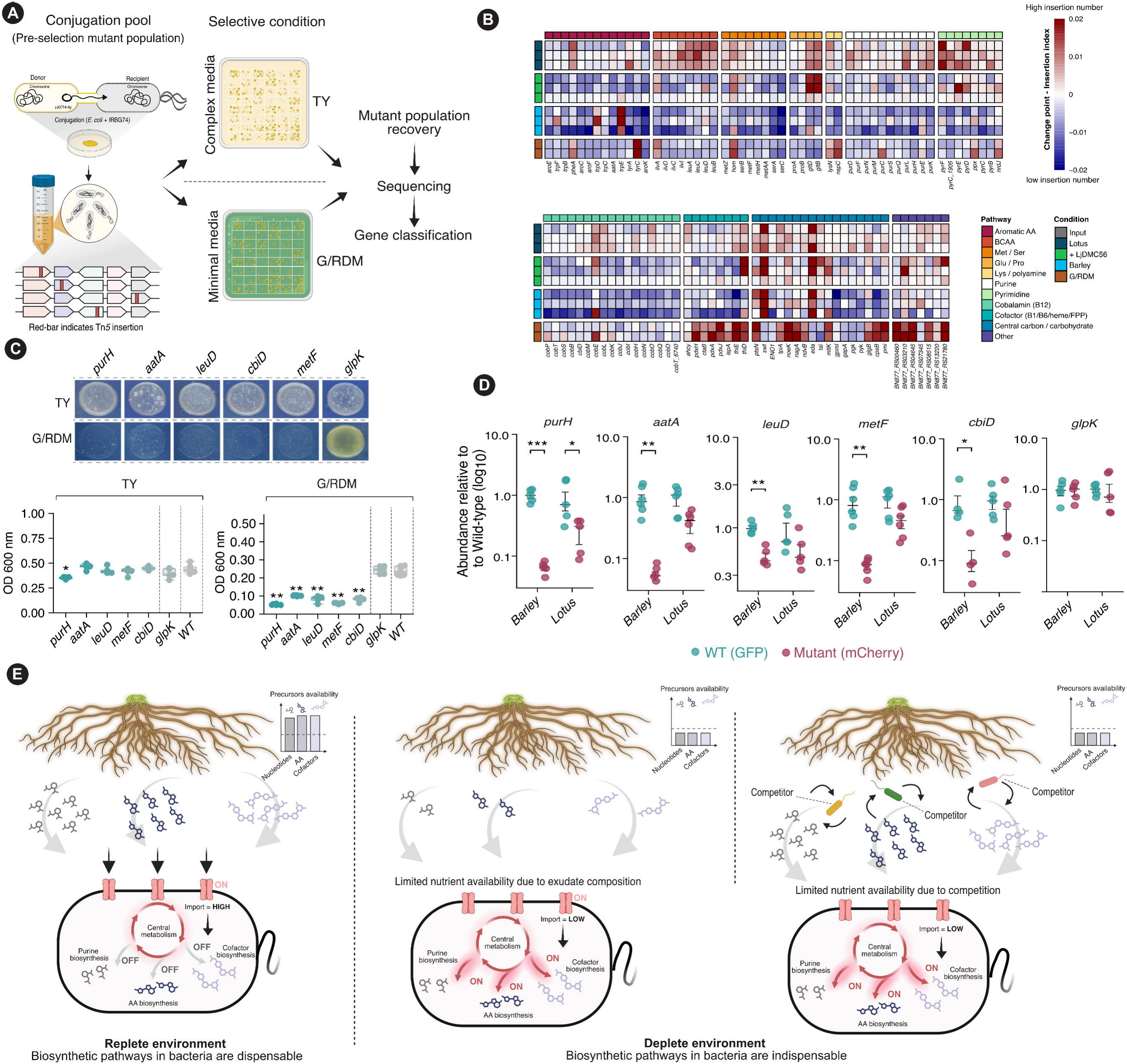
Nutrient limitation reproduces the biosynthetic requirements imposed by host and community context. (A) Experimental design. The pre-selection conjugation pool was plated in parallel on complex (TY) and defined minimal (G/RDM) medium, and the recovered populations were sequenced. (B) Heatmaps show Δ = [(change point)–(insertion index per gene)] (red, high insertion number; blue, low) in the input population and in each condition (Lotus, LjDMC56, barley, G/RDM), with genes grouped by pathway (top colour bar). (C) Growth of pKNOCK insertion mutants on TY and G/RDM. Top, spotted cultures after 72h of growth at 28°C. Bottom, OD₆₀₀ of liquid cultures after 21h; each point is a biological replicate and bars show mean ± SD. Asterisks show significance difference to WT when Wilcoxon test is applied (\**p* < 0.05, \*\**p* < 0.01, \*\*\**p* < 0.001). (D) Competitive colonisation of barley and Lotus. GFP-labelled wild-type and mCherry-labelled mutants were co-inoculated at a 1:1 ratio, and the abundance of each strain in the rhizosphere was quantified by FACS. Values are log₁₀ abundance relative to the wild-type; each point is a biological replicate and bars show mean ± SE. Asterisks show significance difference when Wilcoxon test is applied (\**p* < 0.05, \*\**p* < 0.01, \*\*\**p* < 0.001). (E) Proposed model. When the host supplies amino acids, nucleotides and cofactors (left), IRBG74 imports these precursors and biosynthetic pathways are dispensable. When exudate composition limits their availability (centre) or resident community members compete for them (right), import alone is insufficient and de novo biosynthesis is required for growth and persistence.

The nutritional composition of the growth medium had a marked influence on the genetic requirements of IRBG74. Comparison of the two populations identified 469 genes required under both conditions, including genes involved in several core cellular pathways (Supplementary Figure 4B), alongside 52 genes required exclusively on TY agar and 140 required exclusively on G/RDM agar (Supplementary Figure 4A, C). The G/RDM-specific set was particularly enriched in genes associated with amino acid transport and metabolism (36 genes), coenzyme transport and metabolism (22), nucleotide transport and metabolism (17), and carbohydrate transport and metabolism (14) (Supplementary Figure 4D). These categories accounted for a substantial proportion of the genes uniquely required during growth on minimal medium, consistent with the increased biosynthetic and metabolic demands imposed by the absence of externally supplied nutrients. In contrast, the TY-specific set contained fewer genes overall and was more broadly distributed across functional categories, with several genes assigned to general functions or unknown functions. Inorganic ion transport and metabolism was more represented among TY-specific than G/RDM-specific requirements (8 versus 2 genes), highlighting that the differences between the two conditions were not restricted to biosynthetic pathways (Supplementary Figure 4D).

Notably, the G/RDM-specific requirements largely mirrored those observed during barley colonisation and *Lotus* colonisation in the presence of LjDMC56 (Supplementary Figure 4E), whereas the corresponding genes generally retained high insertion densities during colonisation of *Lotus* alone (Figure 4B). This overlap was particularly evident for genes involved in amino acid biosynthesis (*ilvA, ilvI, leuA, leuB, leuC*), as well as purine and pyrimidine biosynthesis (*pur* and *pyr* clusters) (Figure 4B). These findings suggest that IRBG74 faces similar nutritional constraints during barley colonisation and microbial competition in the *Lotus* rhizosphere, with both conditions increasing its dependence on endogenous biosynthetic capacity. Thus, the genetic requirements associated with these plant-associated environments partly recapitulate those imposed by nutrient limitation *in vitro*.

Together, these findings point to nutrient availability as a common factor shaping the metabolic requirements of IRBG74 across distinct rhizosphere environments. In particular, they suggest that microbial competition shifts the nutritional constraints experienced by IRBG74 in the *Lotus* rhizosphere towards those encountered during barley colonisation.

### 3.5. Host-dependent colonisation defective mutants link nutrient availability to rhizosphere competence

To validate these requirements at the single-mutant level, we selected representative genes from four biosynthetic branches: *aatA* (aspartate aminotransferase, nitrogen entry into the aspartate family), *leuD* (isopropylmalate isomerase, branched-chain amino acid biosynthesis), *metF* (methylenetetrahydrofolate reductase, methionine and one-carbon metabolism), *purH* (bifunctional AICAR transformylase/IMP cyclohydrolase, terminal steps of *de novo* purine biosynthesis) and *cbiD* (anaerobic cobalamin biosynthesis), together with *glpK* (glycerol kinase) as a control. We additionally included *glpK* (glycerol kinase) as a control, as it was dispensable across all tested conditions. Insertional mutants were constructed by single-crossover integration of the modified suicide plasmid, pKNOCK-Km, into each target gene. All five biosynthetic mutants grew comparably to wild type on TY media but failed to grow on G/RDM, whereas *glpK* was unaffected (Figure 4C). These phenotypes are consistent with the absence of amino acids, nucleotides, and cofactors in this medium.

We next assessed whether these biosynthetic mutants resulted in host-dependent colonisation deficiencies. To allow discrimination between isogenic strains, RK2 *ori* plasmids driving constitutive expression of GFP and mCherry were introduced into wild type and mutants, respectively. Mutants were mixed with wild type at 1:1 ratio and were co-inoculated on *Lotus* and barley, and their relative abundance was quantified by fluorescence-activated cell sorting (FACS). The *glpK* mutant, which carries the same pKNOCK insertion and mCherry-expressing plasmid but is not affected in the biosynthetic pathways, served as a control to account for potential fitness effects associated with mutant construction and plasmid carriage. Its competitive performance was indistinguishable from that of the wild type in both hosts, indicating that plasmid carriage did not measurably affect colonisation fitness. On the contrary, all five biosynthetic mutants were significantly outcompeted in barley, whereas in *Lotus* only the *purH* mutant showed a significant defect (Figure 4D), corroborating the results observed at the population level. Hence, we conclude that amino acid, cofactor, and purine biosynthesis contribute to efficient colonisation of barley but are dispensable during colonisation of *Lotus*.

## 4. Discussion

The establishment and persistence of microbial strains in different niches are key determinants of successful microbial performance. Yet the traits that allow bacteria to compete and establish themselves in the rhizosphere of different plant hosts remain poorly understood [6]. Here, we used *Agrobacterium pusense* IRBG74, a competitive root coloniser able to associate with phylogenetically distant hosts [19–22], as a model to investigate the genetic and metabolic basis of host colonisation. By combining genome-wide genetic screening with targeted mutagenesis and physiological characterisation, we identify metabolic flexibility and independence as central traits enabling bacterial proliferation across different host environments and microbial contexts.

We found that IRBG74 has distinct metabolic requirements according to nutrient availability in the rhizosphere (Figure 4E). Under conditions where amino acids, nucleotide precursors and cofactors are more readily available, the strain can exploit environmental resources, supplied by the host, and reduce its dependence on endogenous biosynthesis. Accordingly, mutants defective in these pathways colonised *Lotus* comparably to wild type, indicating that *de novo* synthesis of these metabolites is largely dispensable in this environment (Figures 2, 4E). Conversely, when these precursors are less accessible, the same biosynthetic pathways become necessary to sustain bacterial proliferation. This was observed during barley colonisation (Figure 2) and, notably, when IRBG74 colonised *Lotus* in the presence of a defined microbial community (LjDCM56, Figure 3), where mutants impaired in amino acid, nucleotide and cofactor biosynthesis showed reduced fitness and failed to maintain in the populations. The overlap in gene requirements between these two conditions suggests that colonisation of a host with more restrictive nutrient availability and colonisation of a more permissive host under microbial competition can impose similar metabolic demands.

Competition for shared resources offers a potential explanation for this overlap. Resident microorganisms can restrict the establishment of incoming bacteria by consuming metabolites required for their growth, a mechanism described as *nutrient blocking* in the gut microbiome [50].

This form of competition does not necessarily require direct antagonistic interactions, as overlapping nutritional requirements may be sufficient to limit access to shared resources. Under such conditions, the ability of an incoming strain to synthesise metabolites that are no longer readily available may determine its capacity to establish and persist. This interpretation is consistent with evidence that metabolic independence promotes microbial colonisation and resilience in the gut [51].

Importantly, metabolic independence does not necessarily imply constitutive biosynthetic activity. The *de novo* biosynthesis requires energy and cellular resources, making the uptake of externally available metabolites a potentially more economical strategy when nutrients are sufficiently abundant. Conversely, when nutrient availability declines, or when competing microorganisms deplete shared resources, reliance on external metabolites may become a limitation. The ability to activate endogenous biosynthetic pathways under these conditions could therefore provide a competitive advantage. Thus, rather than constitutive metabolic autonomy, the relevant trait may be metabolic *flexibility*: the capacity to adjust the balance between metabolite uptake and *de novo* biosynthesis according to nutrient availability and the competitive environment.

Together, we see that our findings may have implications for the selection and design of microbial inoculants. Beyond evaluating the ability of candidate strains to colonise a particular host under controlled or low-competition conditions, bioprospecting strategies should also assess their capacity to sustain biosynthesis of essential metabolic building blocks when these are scarce or inaccessible. Strains that perform well in isolation or under permissive laboratory conditions may lack the metabolic flexibility required to establish and persist in field soils, where nutrient availability fluctuates and resident microbial communities impose continuous competition for resources. Future inoculant development strategies should therefore incorporate competitive rhizosphere conditions into fitness screening and consider metabolic independence and biosynthetic capacity as additional selection criteria. This approach could help identify strains with greater resilience to environmental variation and microbial competition, ultimately increasing their likelihood of successful establishment and persistence in complex plant-associated environments.

## Author Contributions

E.V.R., S.F., J.S. and S.R. conceived and designed the experiments. E.V.R. and S.F. performed the experiments, with support from F.B.B., F.L. and S.B. Data analysis was conducted by A.G., B.P., E.V.R. and S.F. E.V.R. and S.F. wrote the first draft of the manuscript, with input from all authors. J.S. and S.R. secured funding for the project.

## Acknowledgements

We thank Dr. Eve Teyssier for assistance with the use of the NovoCyte Quanteon flow cytometer. This work was supported by the Molecular Mechanisms and Dynamics of Plant–Microbe Interactions at the Root–Soil Interface (InRoot) project and the NSECURE project, both funded by the Novo Nordisk Foundation (grant numbers NNF19SA0059362 and NNF23OC0084252, respectively).

## Competing Interest Statement

The authors declare no competing interests.

## Notes

### Competing Interest Statement

The authors have declared no competing interest.

